# Decoding Hand Movements from Low-Channel Stereo EEG Coupled with Forearm EMG

**DOI:** 10.64898/2026.12.17.774784

**Authors:** Ekaterina Kuzmina, Nadezhda Titova, Oleg E. Karpov, Andrey A. Zuev, Gurgen Soghoyan, Mikhail Lebedev

## Abstract

Brain–computer interfaces (BCIs) that decode hand movements hold substantial practical value for restoring mobility in people with paralysis and amputations. It is therefore important to explore diverse BCI designs, ranging from microelectrode arrays that sample single and multiple neurons at high numbers to clinical electrodes that record field potentials and are available in routine neurology and neurosurgery practice. Here we explored BCI decoding based on low-channel stereo-electroencephalography (sEEG). Twenty-six epileptic patients reproduced nine unimanual gestures cued by a prosthetic hand while sEEG data were collected from 5–19 contacts in each participant. In 22 participants, these sEEG recordings were complemented with two channels of forearm surface electromyography (EMG). Using interpretable feature-based decoders and leave-one-session-out validation, sEEG separated movement from rest (F1 = 0.72; chance = 0.50), weakly separated four action families (F1 = 0.33; chance = 0.25), and identified individual gestures only barely above chance (F1 = 0.16; chance = 0.11). EMG alone identified gestures at F1 = 0.43. Adding sEEG did not appreciably improve this performance (F1 = 0.44). Following the cue, sEEG began to represent movement information earlier than EMG. The sEEG-derived movement signal rose after the cue and earlier than the detected EMG onset, survived regression on EMG, and was graded across individual contacts (AUC of 0.718, 0.692, and 0.635 for motor, motor-related, and non-motor recording sites, respectively). We suggest that even though sEEG did not discriminate gestures well, it could still be useful for BCI control as the earliest indication of an upcoming movement and as a signal informative of action observation alongside motor activity. Hand-representing areas should be targeted with sEEG implants for finer decoding of movements.

## I. Introduction

**B**CIs that restore hand mobility have advanced considerably since the early 2000s. Single-unit and multiunit recordings with intracranial electrodes implanted in the motor cortex demonstrated the most impressive results as those BCIs enabled reaching and grasping performed with bionic hands by people with tetraplegia [1]–[3]. This approach is however not without problems as recording quality deteriorates in time because of implant encapsulation. Seeking alternatives is therefore important. High-density electrocorticography (ECoG) over the sensorimotor hand area can be used for decoding individual finger flexions [4], [5] and discrete hand gestures [6]–[8], where high-frequency activity (HFA) is most informative [9], [10]. Overall, good decoding could be achieved with many sensors placed over the cortical representation of the upper limb, and paced and constrained tasks [11]–[13].

sEEG recordings are an another alternative. With this method, depth electrodes are implanted through small burr holes to localize the seizure-onset zone, so their trajectories follow the clinical hypothesis, not the motor map [14], [15]. Even though medical applications of this approach are not specifically designed for motor decoding, testing different BCI designs in this clinical population is valuable because the patients are already implanted and usually do not have contraindications to performing BCI tasks.

Hand movements were decoded from sEEG in several studies, including decoding grasping force [16], gestures [17], individual finger movements from sulcal and white-matter recordings [18], movement direction from the insula [19], and grasping from distributed non-motor areas [20].

sEEG studies agree with the preceding EEG results showing widely distributed movement-related desynchronization of alpha and beta rhythms [21], as well as premovement potentials [22]. Finger identity, by contrast, rests on focal activity in the hand area of primary sensorimotor cortex [23], [24]. Hierarchical and synergy-based accounts of motor control suggest an intermediate level: the type of action, such as flexing versus pinching, could be represented more coarsely and widely than the digit [25]–[28]. An sEEG sample placed for clinical reasons would therefore reach movement presence most easily, and it would reach gesture identity only for the recordings from hand-representing areas.

In this study, we obtained low-channel sEEG recordings (5 to 19 electrodes per patient) through a collaboration with a neurosurgical facility. The electrodes were implanted in epileptic patients and did not specifically target primary motor areas, which are the conditions that a hospital BCI built on existing implants would typically face [29]. With these limitations, we sought to determine how useful a sparse sEEG would be for determining whether the hand moves, what kind of action it performs and which gesture it makes.

As a complement to sEEG recordings, we sampled surface EMG, which is a strong gesture decoder in its own right [30], [31].

The participants made nine hand gestures in response to cues. We used transparent machine-learning methods to decode movement-related information. We expected to find a mismatch: sEEG would detect that a movement was occurring but would do a poorer job of identifying which gesture it was. We then ran several analyses to tackle this mismatch: combining the sEEG and EMG signals (fusion), comparing their timing, assessing the contribution of different brain areas, grouping gestures into categories, and examining differences between participants.

The study makes three contributions. First, we collected a dataset of sEEG and EMG recordings during cued hand gestures. Second, we demonstrated a dissociation in the information each signal carried that held up against alternative explanations. sEEG reliably indicated that a movement was occurring but contained only weak information about which family of action it belonged to, whereas gesture identity could be decoded almost entirely from the EMG recordings. Third, we characterized the sEEG signal: it emerged after the cue and before EMG activity was detected, it was graded across electrodes from motor to non-motor sites (stronger at motor sites, weaker elsewhere), and it was carried by several frequency bands in a time-dependent manner.

## II. Materials and Methods

### A. Participants and clinical setting

The study included 28 adult patients (22 females and 6 males, aged 18 years or older) with drug-resistant epilepsy who underwent sEEG electrode implantation for presurgical evaluation at the Pirogov National Medical and Surgical Center (Moscow, Russia). Electrode number and placement were determined solely by clinical requirements. Experiments were conducted at the bedside in the epilepsy monitoring unit.

The study protocol was approved by the Ethics Committee of the Pirogov National Medical and Surgical Center (Protocol No. 8, October 22, 2025). All participants provided written informed consent.

Of the 28 participants, 26 had usable sEEG recordings (68 sessions, 7452 movement–rest pairs), and 22 of these had usable forearm EMG. Each analysis used the largest set of patients for which it was defined (Table II). The distribution of reaction times and the cross-patient normalization analysis used a 14-patient subset of the EMG cohort.

### B. Recordings

sEEG was exported from the recording system as FIF files and downsampled from 2,000 to 500 Hz. Surface EMG was downsampled from 2,000 to 1000 Hz. The EMG recordings were bipolar. They were obtained from forearm flexors and extensors channels. Band-pass filtering (10-150 Hz)was applied to the EMGs during feature extraction.

### C. Task and labels

Each trial was cued by a bionic prosthetic hand placed in front of the patient, which performed the target gesture. Patients were instructed to reproduce it with their own hand. The prosthesis was driven by a computer, which also streamed event markers as a Lab Streaming Layer (LSL). Nine gestures were used: (1-5) flexion of the index, middle, ring and pinky fingers and the thumb, (6) fist clench, and (7-8) pinch of the thumb and the index finger and middle finger, and (9) index–middle-thumb pinch, presented in mixed order within a session. Each gesture was followed by opening the hand. A MOVE epoch was defined as the period from the gesture cue to the open-hand cue, and a REST epoch was defined as the period preceding the gesture cue.

Movement presence was defined against a fixed-length window from the middle of the inter-trial interval, starting at least 400 ms after the open-hand cue and ending at least 150 ms before the next gesture cue, and accepted only if the EMG envelope stayed below *µ* + 2.5*σ* of the rest baseline (relaxed to 3.5*σ* if fewer than 30% of windows were kept). The presence contrast compared the first 500 ms after detected gesture onset with this window. Three further contrasts used the same gesture window against the first 500 ms of hand opening, the 500 ms after the go-cue in trials whose EMG onset came later, and a late hold window (the last 500 ms of MOVE, starting at least 200 ms after onset) against quiet rest.

We defined four decoding tasks: (1) presence (gesture versus quiet rest); (2) identity (nine-way classification of MOVE epochs); (3) action family, a taxonomy fixed before analysis: flexion of index, middle, ring, or pinky, pinch (three pinches), fist clench, and thumb flexion; and within-family identity among the four flexions or the three pinches. Nominal chance (1*/K*) was quoted for orientation; empirical chance was estimated by permutation.

### D. Timing and synchronization

Paired sEEG and EMG files were separate exports of the same recording session. The two exports shared the identical LSL annotation timelines. Detected surface EMG onset was used as the movement clock.

### E. Preprocessing

Sessions were loaded with MNE-Python [32]. Noisy recording starts and ends were cropped, annotations were mapped to canonical codes, and unpaired markers at session boundaries were trimmed. MOVE and REST epochs were cut and zero-padded. sEEG and EMG trial lists were paired by matching their label sequences.

EMG onset was detected per trial with the Bonato detector [33] on the EMG envelope against a quiet baseline from the middle of the inter-trial interval, with thresholds of 2*×* and 3.5*×* the rest standard deviation, a 25 ms dwell and a search window from 80 to 1500 ms after the cue. For onset-aligned HFA analyses, a Teager–Kaiser-boosted envelope [34] was used with the same search window. Detection succeeded in 20–97% of trials (median 69%). An EMG gate removed MOVE trials in which the muscle was already active at the cue and REST windows that were not quiet.

### F. Anatomical labels

Contact locations were mapped to area labels from the clinical implant tables. Location classes were defined as the motor class comprises premotor cortex (PM), the supplementary motor area (SA) and the paracentral lobule (LP). No contact was confirmed in the hand knob of the primary motor or somatosensory cortex, so this class represented non-primary motor areas. The motor-related class comprised cingulate, paracentral-sulcus, central-sulcus, opercular, parietal and insular targets. All other contacts were classed as non-motor.

### G Features

Features were computed on the active window after a 300 ms leading baseline, excluding padding. For each sEEG contact, we extracted 63 features: 11 time-domain statistics (moments, RMS, peak-to-peak, zero crossings, line length, Hjorth mobility and complexity); 10 spectral features (log Welch power in 1–4, 4–8, 8–13, 13–30, 30–59, 60–90 and 90–150 Hz, total power, spectral entropy, peak frequency); 35 envelope-shape features (Hilbert envelope mean, maximum, energy, time of peak and half-maximum duration in the seven bands, using fourth-order Butterworth filters); and 7 event-related desynchronization terms (active minus baseline log power). Pairwise correlations of 60–150 Hz envelopes across contacts were added in whole-implant models.

EMG features followed the myoelectric-control literature [30], [31]. A basic set comprised per-channel amplitude (mean absolute value, RMS, integrated EMG), waveform length, zero crossings, envelope statistics, active fraction and log power in 20–60, 60–120, 120–250 and 250–450 Hz, plus flexor–extensor ratios, envelope correlation and co-contraction. An extended set added slope-sign changes, Willison amplitude, higher moments, mean and median frequency, relative band powers, per-band envelope shape, AR(6) coefficients and occupancy above 0.5–2*×* RMS.

For cross-patient models we used a channel-agnostic representation in which each per-contact feature was replaced by its mean, standard deviation, minimum, maximum and median across contacts, so that implants of different sizes shared one model.

### H. Classifiers and validation

Every decoder was a scikit-learn pipeline [35]: standardization, univariate feature selection (*k* = min(40, *d*) by ANOVA *F* ) and shrinkage linear discriminant analysis (LDA), chosen before analysis, with balanced class weights. Two alternatives did not change any conclusion: nested selection among five classifiers within the training sessions differed from LDA by at most 0.03 F1, and the uncorrected best of five classifiers, chosen after seeing the test session, by at most 0.06. Time-resolved decoding, the window-width sweep, onset-aligned bin decoding, full-cycle epochs and the normalization columns of the transfer analysis reported the best of two to five classifiers. The short-window results were re-run with LDA.

Within-patient validation was leave-one-session-out (LOSO). A decoder was trained on all but one session of a patient and tested on the held-out session, and the patient score is the mean over folds. Cross-patient validation was leave-one-patient-out (LOPO) with channel-agnostic features; it measures transfer to a new implant.

### I. Analyses

#### Fusion

sEEG-only, EMG-only and concatenated sEEG+EMG decoders were compared. Concatenated models used either one shared selector (*k* = 40) or separate selectors (*k* = 20 per modality). In late fusion, separate sEEG and EMG decoders produced out-of-fold class probabilities that a logistic model combined [36]. A control shuffled sEEG rows within class, which preserved class-conditional sEEG distributions but broke trial pairing. Equivalence of sEEG+EMG and EMG was tested by two one-sided tests (TOST) at a pre-specified margin of *±*0.02 F1 [37]. Incremental information was also scored as the change in log-loss (bits) and Brier score.

#### Muscle leakage

Three controls were used to test the possibility of sEEG being contaminated with forearm-EMG artifact. (i) Magnitude-squared coherence (MSC) between simultaneous sEEG and EMG in 60–200 Hz and 8–13 Hz, compared with trial-shuffled pairs. (ii) Within each training fold, sEEG features were regressed on the full EMG feature set (ridge or RBF kernel ridge) and the fitted map was applied to the test fold; decoding was repeated on the sEEG residuals. Because this removed all sEEG variance shared with EMG, including shared physiological variance, it was a conservative control. (iii) Bipolar derivations of neighboring electrodes in the same area were compared with the corresponding monopolar subset. As an epoch-length control, epochs were redefined from one gesture cue to the next, and a decoder given only epoch duration was run.

#### Timing

Sliding 300-ms windows (100 ms step) were decoded cue-locked from *−*900 ms and onset-locked around detected EMG onset; each MOVE window was compared with a quiet-rest window of the same length. Because a window centered near onset still contains post-onset samples, claims about decoding before onset use windows that end at or before detected onset, or cue-locked windows kept only if they end at least 50 ms before that trial’s onset. A window-width sweep cropped [*−W*, 0] ms before onset and, separately, [0, *W* ] after the cue in trials whose onset came later than *W*, for *W* from 50 to 800 ms. Short windows were repeated with causal filters, with gaps of 100–200 ms before onset and without bands below 4 Hz. In a separate analysis, EMG served only as a clock: 100 ms bins of log HFA (70–145 Hz) and beta (13–30 Hz) power from *−*300 to +600 ms around onset were decoded, with median-onset and *±*300 ms jitter controls.

#### Anatomy

We correlated patient F1 with the fraction of motor and motor-related electrodes (Spearman, 5000-sample bootstrap CI, partial correlation on electrode count; EMG F1 as a negative control) and decoded with groups of contacts restricted to one anatomical class. We then decoded every electrode alone (63 features, LDA) and modeled its LOSO ROC-AUC (presence) or one-versus-rest macro AUC (identity) with a nested mixed model, AUC *∼* class + hemisphere, with random intercepts for patient and for electrode shaft within patient. Electrodes on one shaft share a random intercept. Inference used permutation of anatomical classes at the shaft level within patients (*B* = 5000) and a patient-level bootstrap; within-patient contrasts were computed for patients with electrodes in both classes. Area-level estimates were patient-centred and shrunk toward their class mean by empirical Bayes [38].

#### Neurophysiology

Cue-locked (*−*0.5 to +1.0 s) and onset-locked (*−*0.4 to +0.4 s) time–frequency maps were computed with Morlet wavelets from 2 to 150 Hz (three to ten cycles) on class-mean contact traces, averaged as power across trials, and expressed as 10 log_10_ of MOVE power over quiet-rest power (800 ms windows). Single trials were reflect-padded; the outer *∼*150 ms of each map can carry edge effects. Patient-mean maps were tested against 0 dB with a one-sample cluster permutation (*B* = 1000) [39]. Band-specific decoding used the same LDA pipeline on one band at a time (delta 1–4, theta 4–8, alpha 8–13, beta 13–30, low gamma 30–59 and HFA 60–150 Hz; Welch power, envelope shape and desynchronization of that band, with pairwise envelope correlations added to HFA) and on all features except that band. Temporal generalization [40] trained the decoder at cue-locked window *t*_1_ and tested it at *t*_2_ (300 ms windows, 200 ms step).

#### Action class

Decoders were retrained on class and within-class labels. A cascade (class first, then gesture within the predicted family) was scored as a nine-way decoder. To compare levels at a matched number of classes, we built three-way problems that either crossed classes (one flexion, one pinch and fist; all 12 combinations) or stayed within one family (every triple of flexions; the three pinches), with equal trial counts per class. Pairwise LOSO accuracy on all 36 gesture pairs gave a 9 *×* 9 representational dissimilarity matrix per patient and modality [41]; a class model (same versus different class) was fitted to the sEEG matrix with and without the EMG matrix as a covariate.

#### Cross-patient structure

To test whether a shared sEEG code became detectable when single-patient noise was reduced, we averaged same-class sEEG trials across groups of *k* patients (patient-wise *z*-scored, channel-agnostic summaries computed over all contacts or within anatomical classes) and decoded the averaged trials by stratified five-fold cross-validation, with class-shuffled pairing as a control. Source trials were sampled without replacement, so no source trial entered both a training and a test average. Because the five-fold split was not session-blocked and the *z*-score used all unlabeled trials of a patient, we repeated the analysis with each patient’s last session held out and with *z*-scores taken from the first session only. Transfer was tested by training on the average of *k* patients and testing on a patient outside the group. In LOPO, the held-out patient’s features were *z*-scored with that patient’s own unlabeled data or quantile-normalized; a control used the statistics of a random other patient, and a variant used only a calibration segment. Success thresholds (0.62 for presence, 0.24 for sEEG+EMG identity) were set in advance.

### J. Statistics

The mean across patients was analyzed. Contrasts used an exact sign-flip test of that mean and a BCa 95% confidence interval (*B* = 10 000). Empirical chance was the median of a session-preserving permutation null of the same LDA pipeline (*B* = 200 per patient; group null *B* = 1000; *p* = (*b* + 1)*/*(*B* + 1)) [42], estimated on the 12-patient subset. Holm correction was applied within three pre-specified families: sEEG versus empirical chance for presence, identity, family and the two within-family tasks; the three class-matched and representational contrasts; and the two anatomical terms of the presence mixed model. Band-wise and temporal-generalization tests used the same sign-flip test and BCa interval and were not part of the Holm families.

## III. Results

### A. Recording conditions

Fig. 1 and Table I summarize the experimental settings and recordings. The detected EMG onset ranged from 80 to 1832 ms after the go-cue (14-patient subset, 2615 trials, interquartile range 374–757 ms); patient medians spanned 261 to 959 ms (623 ms across the EMG cohort). The period before onset corresponded to preparatory activity. Thus, in the trial of Fig. 1C, both contacts carry large slow fluctuations and HFA bursts that are not time-locked to EMG onset. The EMG gate kept 93–100% of MOVE trials and 87–99% of REST windows per patient. A clean onset was found in 20–97% of gated trials, so the onset-locked analyses represent patient-dependent subsets. Sessions were unequal: in the most extreme folds, the held-out session contained 6% of a patient’s trials.

**Fig. 1.**
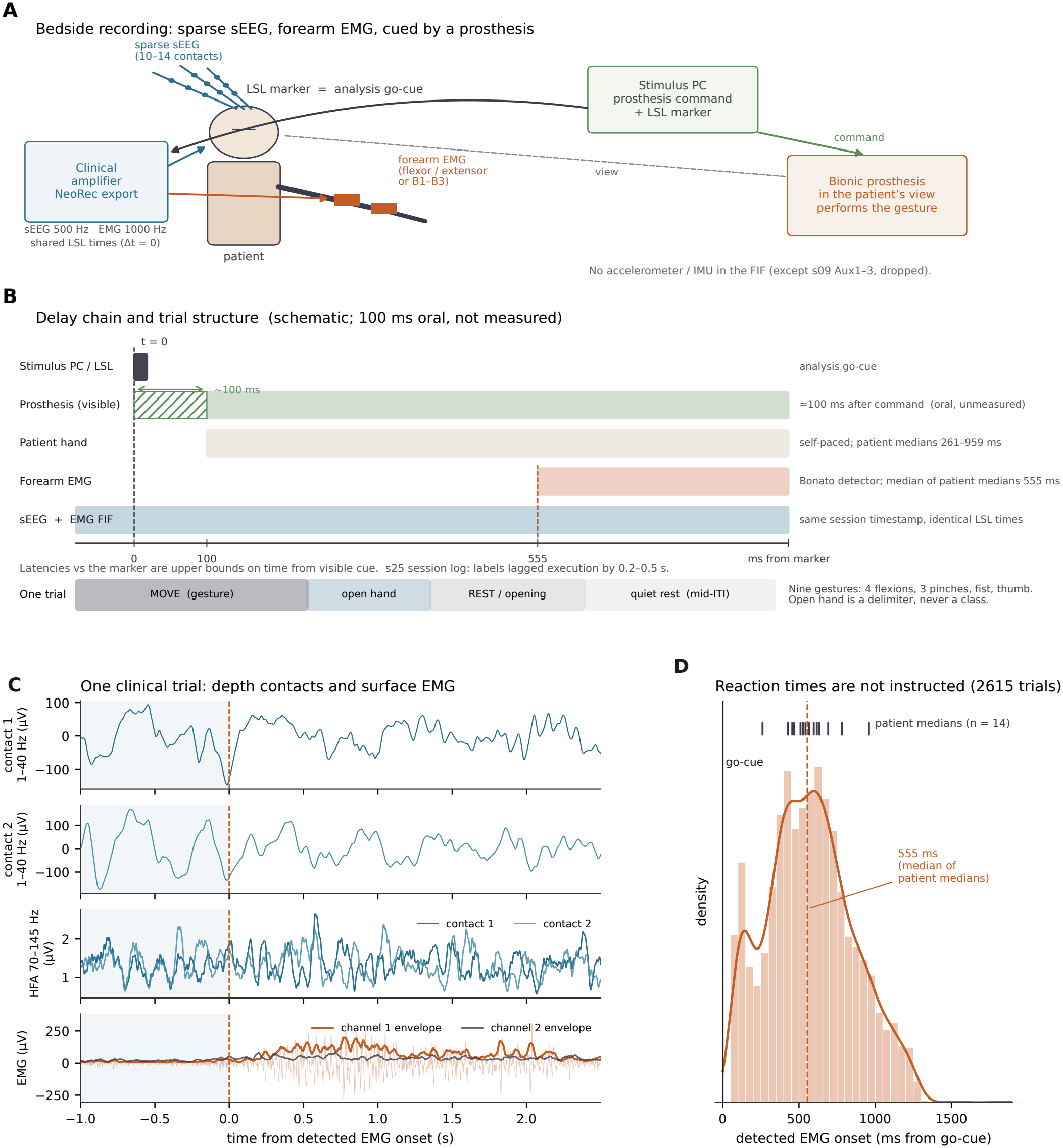
Experimental settings and examples of recordings . (A) Bedside setting after sEEG implantation: implanted electrodes, clinical amplifier, forearm surface EMG, and a bionic prosthesis driven by the stimulus computer. The LSL marker streamed at the prosthesis command is the go-cue. Paired sEEG (500 Hz) and EMG (1000 Hz) files share the session timestamp and LSL times. (B) Delay chain and trial structure. Detected EMG onset serves as the movement clock; latencies versus the marker are upper bounds on time from the visible cue. (C) One trial aligned to detected EMG onset (dashed line; shaded: 1 s before onset). Top two rows: two depth electrodes recorded on amplifier inputs labeled, 1–40 Hz. Third row: their 70–145 Hz amplitude envelopes. Bottom: raw EMG and envelopes of two forearm channels. The pre-onset period represents preparatory activity, and the sEEG traces carry no obvious event at onset. (D) Distribution of detected EMG onsets relative to the go-cue in the 14-patient subset (histogram and kernel density); ticks mark patient medians.

**TABLE I.** EMG cohort. s essions and MOVE–REST pairs after sEEG–EMG alignment. Twenty patients with at least two paired sessions enter within-patient LOSO; s18 and s20 enter only cross-patient analyses. Onset statistics are from the bonato detector against a quiet rest baseline; the percentage in parentheses is the share of gated MOVE trials with a detected onset.

| Patient | Sessions | Pairs | sEEG contacts | EMG channels | EMG channels | Onset median (ms) | Onset IQR (ms) | LOSO |
|---|---|---|---|---|---|---|---|---|
| s06 | 4 | 384 | 13 | 2 | flexor, extensor | 639 | 554–738 (81%) | yes |
| s07 | 2 | 131 | 8 | 2 | flexor, extensor | 710 | 509–872 (70%) | yes |
| s08 | 2 | 125 | 19 | 2 | flexor, extensor | 798 | 575–958 (73%) | yes |
| s09 | 4 | 419 | 5 | 2 | flexor, extensor | 541 | 429–684 (73%) | yes |
| s10 | 4 | 393 | 10 | 2 | flexor, extensor | 648 | 522–811 (60%) | yes |
| s11 | 2 | 267 | 11 | 3 | B1–B3 bipolar | 541 | 280–656 (20%) | yes |
| s12 | 4 | 411 | 10 | 2 | flexor, extensor | 696 | 580–872 (65%) | yes |
| s13 | 2 | 152 | 19 | 2 | flexor, extensor | 833 | 521–1040 (57%) | yes |
| s14 | 3 | 186 | 10 | 3 | B1–B3 bipolar | 261 | 154–426 (97%) | yes |
| s15 | 3 | 265 | 11 | 2 | flexor, extensor | 577 | 440–727 (57%) | yes |
| s16 | 2 | 246 | 12 | 2 | flexor, extensor | 553 | 443–626 (96%) | yes |
| s17 | 3 | 265 | 11 | 2 | flexor, extensor | 460 | 399–540 (78%) | yes |
| s18 | 1 | 71 | 12 | 2 | flexor, extensor | 601 | 374–963 (67%) | no |
| s20 | 1 | 147 | 14 | 2 | flexor, extensor | 642 | 444–878 (82%) | no |
| s21 | 2 | 61 | 11 | 2 | flexor, extensor | 625 | 175–958 (44%) | yes |
| s22 | 2 | 219 | 10 | 2 | flexor, extensor | 467 | 224–816 (60%) | yes |
| s23 | 2 | 204 | 12 | 2 | flexor, extensor | 966 | 775–1086 (44%) | yes |
| s24 | 3 | 342 | 12 | 2 | flexor, extensor | 432 | 350–559 (90%) | yes |
| s25 | 3 | 552 | 11 | 2 | flexor, extensor | 790 | 632–946 (68%) | yes<sup>*b*</sup> |
| s27 | 2 | 448 | 10 | 2 | flexor, extensor | 527 | 342–721 (54%) | yes |
| s29 | 2 | 447 | 12 | 2 | flexor, extensor | 698 | 570–830 (49%) | yes |
| s30 | 2 | 326 | 10 | 2 | flexor, extensor | 620 | 506–761 (74%) | yes |
| Total | 55 | 6061 | 5–19 | 2–3 |  | 623<sup>*a*</sup> |  | 20 |

<sup>*a*</sup>Median of patient medians. <sup>*b*</sup>Session log: labels lagged execution by 0.2–0.5 s. Membership of the anatomy set is listed in Supplementary Table S1.

**TABLE II.** Patient sets, the analyses that use them, and the classifier .LDA: shrinkage linear discriminant analysis, fixed before analysis. Best of several: the highest-scoring of two to five classifiers, slightly optimistic relative to LDA (Supplementary Table S8).

| Set | Patients | Analyses | Classifier |
|---|---|---|---|
| Within-patient (LOSO) | 20 | Presence, family, identity (Table III); rest-window contrasts; EMG residualization; bipolar control (12 patients with same-area neighbours); anatomical contact groups; band-wise decoding; cascade | LDA |
| Cross-patient (LOPO) | 22 | Transfer to a new patient (Table III); sEEG–EMG coherence | LDA |
| Anatomy set | 22 | Single-contact decoding, mixed model, area estimates; patient-level coverage | LDA |
| 12-patient subset | 12 | Fusion (feature share, separate selectors, stacking); class-matched and representational analyses; cross-patient averaging; temporal generalization; empirical chance | LDA |
|  |  | Time-resolved decoding; window-width sweep; onset-aligned bins; full-cycle epochs | Best of several |
| 14-patient subset | 14 | Reaction-time distribution; normalization in LOPO | LDA (raw); best of several (normalized) |

### B. sEEG detects movement; gesture identity comes from EMG

Table III gives the main result. Within patients, sEEG separated the first 500 ms after detected gesture onset from quiet rest at macro-F_1_ 0.722 (empirical chance 0.50; 95% CI [0.663, 0.782]). EMG reached 0.786 (difference from sEEG +0.064, CI [0.005, 0.114], *p* = 0.037) and sEEG+EMG 0.798. Nine-gesture identity from sEEG was 0.156: above the nominal 1*/*9 and the empirical chance of 0.103 (group permutation *p* = 0.001) but far below EMG (0.432). Adding sEEG to EMG did not change identity (0.436; equivalent to EMG within *±*0.02 F1, TOST *p* = 0.001), and the gain over sEEG alone held in 19 of 20 patients (Fig. 2A). Action family was intermediate: 0.330 from sEEG against an empirical chance of 0.24, and 0.513 from EMG.

**TABLE III.**
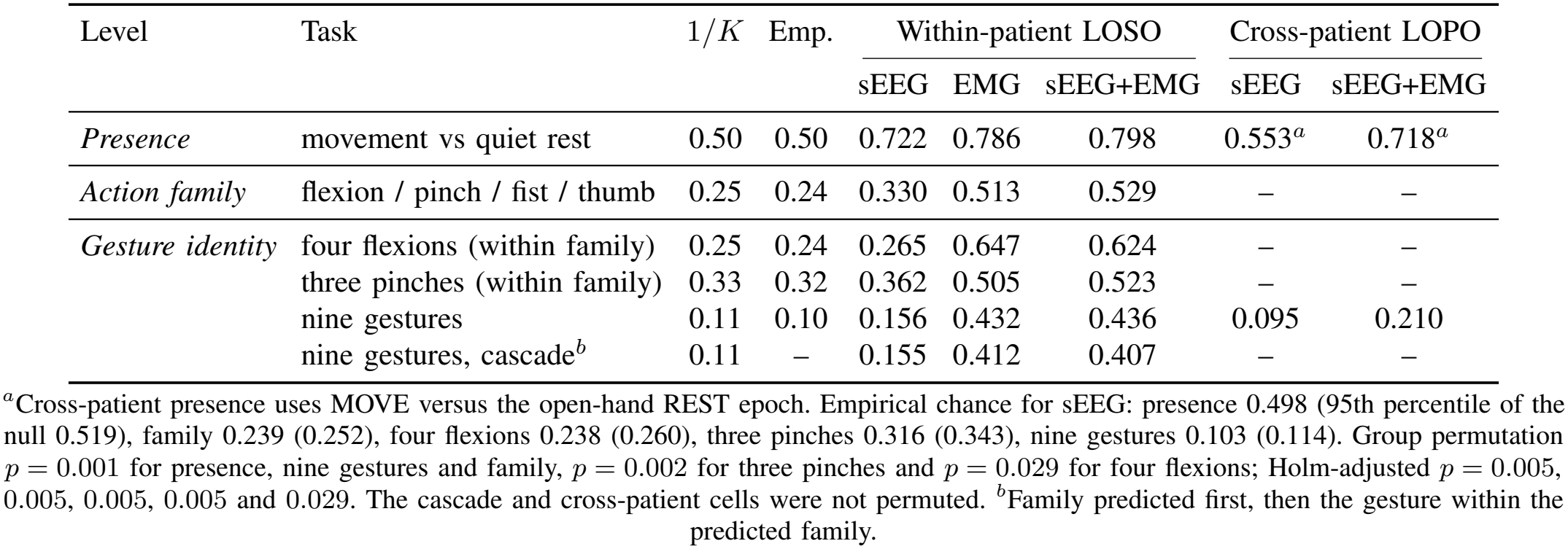
Decoding at three levels of description. Mean macro-F_1_ across patients, shrinkage LDA. Within-patient LOSO: 20 patients with at least two paired sessions; cross-patient LOPO with channel-agnostic features: 22 patients. seeg+emg: features concatenated before a shared selector. Wthin-patient presence is the first 500 ms after gesture onset versus quiet rest. nominal chance is 1*/k* ; empirical chance is the median of the group permutation null of the sEEG pipeline (labels shuffled within sessions, *b* = 1000, 12-patient subset). 95% BCa confidence intervals for each LOSO cell are in Supplementary table S29.

| Level | Task | 1/*K* | Emp. | Within-patient LOSO |  |  | Cross-patient LOPO |  |
|  |  |  |  | sEEG | EMG | sEEG+EMG | sEEG | sEEG+EMG |
|---|---|---|---|---|---|---|---|---|
| *Presence* | movement vs quiet rest | 0.50 | 0.50 | 0.722 | 0.786 | 0.798 | 0.553<sup>*a*</sup> | 0.718<sup>*a*</sup> |
| *Action family* | flexion / pinch / fist / thumb | 0.25 | 0.24 | 0.330 | 0.513 | 0.529 | – | – |
| *Gesture identity* | four flexions (within family) | 0.25 | 0.24 | 0.265 | 0.647 | 0.624 | – | – |
|  | three pinches (within family) | 0.33 | 0.32 | 0.362 | 0.505 | 0.523 | – | – |
|  | nine gestures | 0.11 | 0.10 | 0.156 | 0.432 | 0.436 | 0.095 | 0.210 |
|  | nine gestures, cascade<sup>*b*</sup> | 0.11 | – | 0.155 | 0.412 | 0.407 | – | – |

<sup>*a*</sup>Cross-patient presence uses MOVE versus the open-hand REST epoch. Empirical chance for sEEG: presence 0.498 (95th percentile of the null 0.519), family 0.239 (0.252), four flexions 0.238 (0.260), three pinches 0.316 (0.343), nine gestures 0.103 (0.114). Group permutation *p* = 0.001 for presence, nine gestures and family, *p* = 0.002 for three pinches and *p* = 0.029 for four flexions; Holm-adjusted *p* = 0.005, 0.005, 0.005, 0.005 and 0.029. The cascade and cross-patient cells were not permuted. <sup>*b*</sup>Family predicted first, then the gesture within the predicted family.

**Fig. 2.**
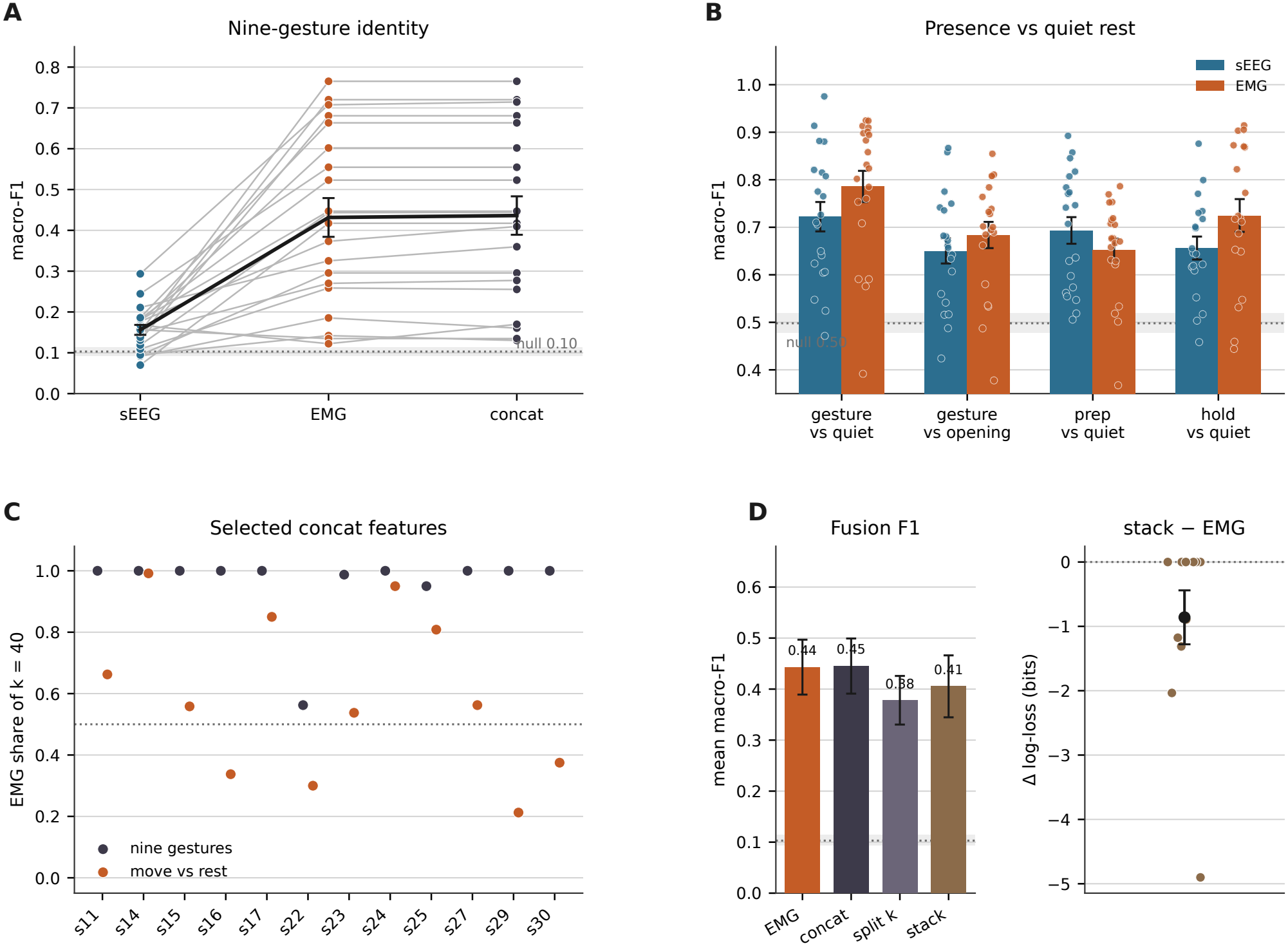
Movement presence versus gesture identity (within-patient LOSO, shrinkage LDA, 20 patients unless noted). (A) Nine-gesture macro-F_1_ for sEEG, EMG and sEEG+EMG (“concat”); grey lines are patients, black is mean *±* SEM. Means 0.156, 0.432 and 0.436. Shaded band: 5th–95th percentile of the group permutation null (median 0.103). (B) Four 500 ms presence contrasts against quiet rest or hand opening. Bars: mean; dots: patients; shaded: permutation null for gesture versus quiet rest (median 0.498). (C) Share of EMG features among the 40 selected by a shared selector, per patient (12-patient subset): about 1.0 for identity except s22, mixed for presence. (D) Fusion for nine gestures (12-patient subset). Left: mean F1 for EMG, shared selector, separate selectors (*k* = 20 + 20) and stacked model. Right: change in log-loss (bits) when stacking sEEG onto EMG; negative values mean better calibration.

Contrasting the gesture window with the first 500 ms of hand opening lowered scores (sEEG 0.650, EMG 0.684). The 500 ms after the cue, in trials whose EMG onset came later, gave 0.693 for sEEG and 0.653 for EMG, and a late hold window gave 0.656 and 0.725.

The weak identity score is not a failure of fusion. When sEEG and EMG features competed for one selector, 96% of the selected features were EMG for identity, against 60% for presence (Fig. 2C). Giving each modality its own selector lowered identity relative to EMG (*−*0.065, CI [*−*0.102, *−*0.023], *p* = 0.014), and a stacked model with a separate sEEG decoder reached 0.405, not above EMG (*p* = 0.25) and no better than the same model with sEEG shuffled within class (*p* = 0.44; Fig. 2D). Stacking reduced log-loss by 0.86 bits, a reduction that did not reach significance (*p* = 0.062). For presence, sEEG+EMG was not significantly above EMG (+0.013, *p* = 0.34). sEEG therefore adds little incremental identity information to EMG under our decoders. The same held for every anatomical group of contacts: without EMG, identity stayed between 0.13 and 0.17; with EMG, it reached 0.29–0.41.

Across patients, the split was preserved at a lower level. With channel-agnostic features, LOPO presence was 0.553 for sEEG and 0.718 for sEEG+EMG, whereas sEEG identity was at chance (0.095).

### C. The sEEG movement signal was not contaminated by forearm EMG

Three controls tested whether sEEG recorded forearm muscle activity (Fig. 3, Table IV). First, coherence between simultaneous sEEG and EMG in 60–200 Hz was about 0.05 in every patient and indistinguishable from shuffled trial pairs (+0.0007, *p* = 0.064). Broadband muscle contamination would raise high-frequency coherence above this floor. Coherence at 8–13 Hz was about 0.25, which exceeds the corticomuscular coherence usually reported [43].

**TABLE IV.** Controls for muscle leakage into SEEG. Residual rows: within-patient LOSO,shrinkage LDA, 20patients; sEEG features were regressed, within each training fold, on the full EMG feature set (ridge or RBFkernel ridge, using all EMGfeatures), and the fitted map was applied to the test fold. Δ is after minus before, with a sign-flip test of the mean and a BCa 95% CI.

| Control | Task (chance) | Before | After | Δ [95% CI] | *p* |
|---|---|---|---|---|---|
| Ridge residual | nine gestures (0.11) | 0.157 | 0.110 | −0.047 [−0.064, −0.033] | < 0.001 |
|  | action family (0.25) | 0.332 | 0.248 | −0.085 [−0.106, −0.062] | < 0.001 |
|  | movement vs rest (0.50)<sup>*a*</sup> | 0.744 | 0.590 | −0.153 [−0.188, −0.120] | < 0.001 |
| Kernel-ridge residual | nine gestures (0.11) | 0.157 | 0.102 | −0.055 [−0.081, −0.039] | < 0.001 |
|  | action family (0.25) | 0.332 | 0.247 | −0.086 [−0.115, −0.058] | < 0.001 |
|  | movement vs rest (0.50)<sup>*a*</sup> | 0.744 | 0.603 | −0.141 [−0.172, −0.108] | < 0.001 |
| Bipolar vs monopolar<sup>*b*</sup> | nine gestures (0.11) | 0.148 | 0.153 | +0.005 [−0.012, +0.021] | 0.73 |
|  | action family (0.25) | 0.314 | 0.330 | +0.015 [+0.002, +0.028] | 0.034 |
| Coherence, 22 patients | MSC 60–200 Hz vs shuffle | 0.052 | 0.052 | +0.0007 [0.000, +0.002] | 0.064 |
|  | MSC 60–200 Hz vs 8–13 Hz | – | – | −0.198 [−0.217, −0.177] | – |

<sup>*a*</sup>MOVE versus the open-hand REST epoch. Two-sided tests of residual F1 against chance: nine gestures ridge *p* = 0.90, kernel *p* = 0.35; family ridge *p* = 0.85, kernel *p* = 0.79; presence ridge and kernel *p* < 0.001. Residualization also removes physiological variance shared by brain and muscle, so a drop to chance does not distinguish leakage from genuine corticospinal coupling. <sup>*b*</sup>Same-area neighbouring contacts, 12 patients.

**Fig. 3.**
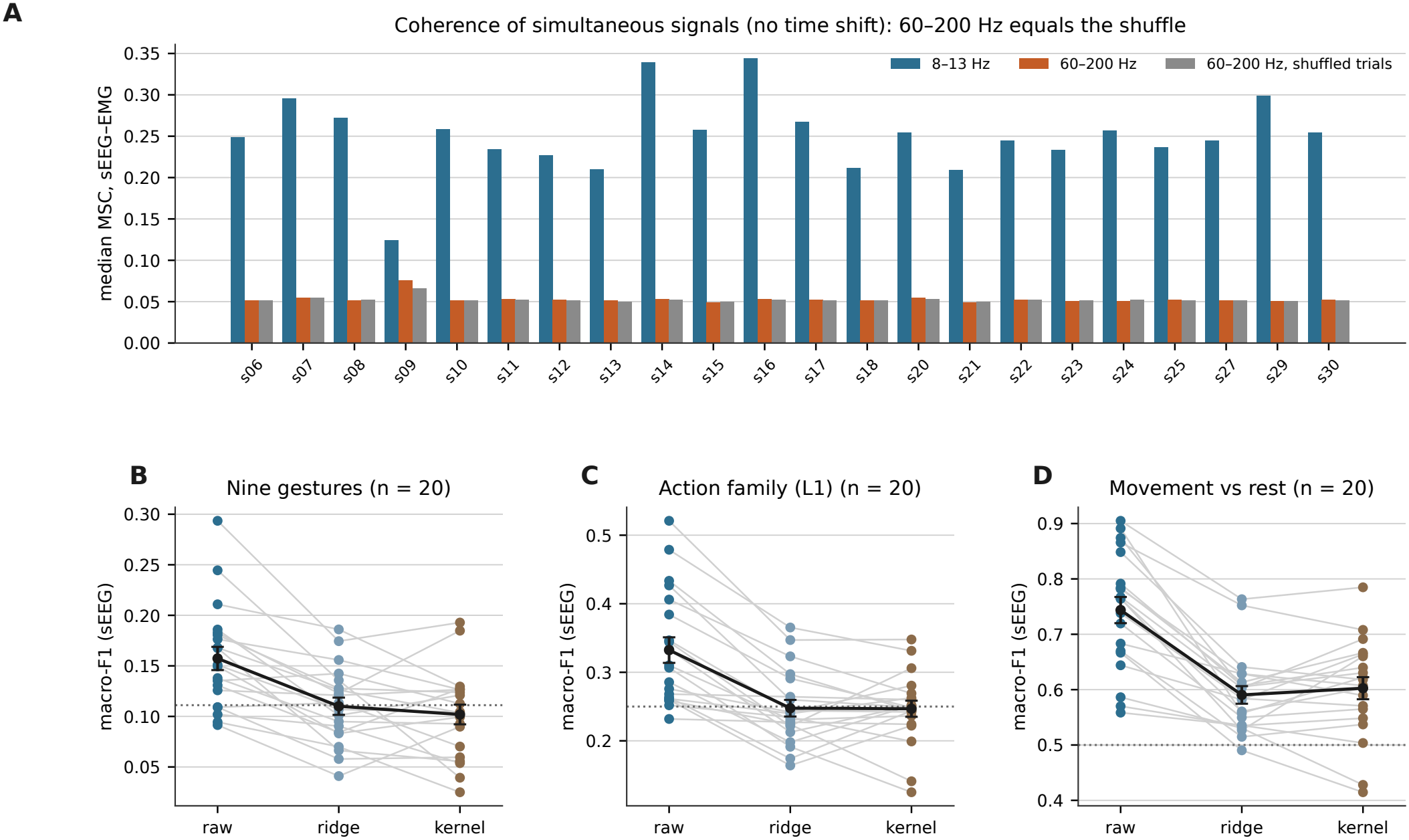
Muscle leakage controls. (A) Median sEEG–EMG magnitude-squared coherence per patient between simultaneous signals: 8–13 Hz (blue), 60–200 Hz (orange) and 60–200 Hz with shuffled trial pairing (grey). High-frequency coherence equals the shuffle in every patient. (B–D) Within-patient macro-F_1_ of sEEG before and after residualizing on the full EMG feature set (20 patients, shrinkage LDA) with ridge and RBF kernel ridge. Identity and family fall to chance; presence remains above chance. Black: mean *±* SEM; dotted: chance (0.11, 0.25, 0.50). Bipolar re-referencing is reported in Table IV.

Second, regressing sEEG features on the full EMG feature set within each training fold and decoding the residuals reduced identity and family to chance (identity 0.157 to 0.110, family 0.332 to 0.248 with ridge regression; kernel ridge 0.102 and 0.247; two-sided *p ≥* 0.35 against chance). Presence fell by about 0.15 but remained above chance in all 20 patients (ridge 0.590, kernel ridge 0.603; *p <* 0.001). This control used MOVE versus the open-hand REST epoch (0.744 before residualization). Because residualization also removes physiological variance that brain and muscle share, a drop to chance does not by itself indicate leakage.

Third, bipolar derivations of neighboring same-area contacts, which cancel signals common to both, did not lower identity or family decoding (12 patients; identity +0.005, *p* = 0.73; family +0.015, *p* = 0.034). Together, these controls make the EMG-contamination explanation of the presence signal unlikely. However, they do not exclude facial, cervical or ocular muscle activity, which was not recorded.

Epoch length did not drive the results either. With epochs that span the full cycle from one gesture cue to the next (median 3.9 s), sEEG identity was 0.150, EMG 0.369 and sEEG family 0.313, whereas a decoder given only epoch duration stayed at chance for identity (0.109) and near chance for family (0.264).

### D. Movement information appears after the cue and before detected EMG onset

Cue-locked 300 ms windows mix post-onset samples into the period before onset whenever the reaction time is shorter than the window. With a trial-wise cutoff that kept a window only if it ended at least 50 ms before that trial’s detected onset, sEEG presence was at chance before the cue (0.50) and rose after it (0.54 at a window centre of 50 ms, 0.69 at 350 ms), above EMG (Fig. 4A). Aligned to detected EMG onset, sEEG decoded presence in windows that ended at onset: 0.680 for [*−*300, 0] ms against 0.595 for EMG, and 0.608 for [*−*50, 0] ms (Fig. 4B). At 50 ms, the decoder relied on time-domain features (0.611) rather than on the 60–150 Hz envelope (0.513, *p* = 0.24); spectral features below 20 Hz are undefined at this length. The result held with causal filters (0.597 at 50 ms, 0.667 at 300 ms), without bands below 4 Hz (0.600 and 0.682), and in 300 ms windows ending 100 or 200 ms before onset (0.644 and 0.594). A 50 ms window ending 300 ms before onset was only marginally above chance (0.538, *p* = 0.06).

**Fig. 4.**
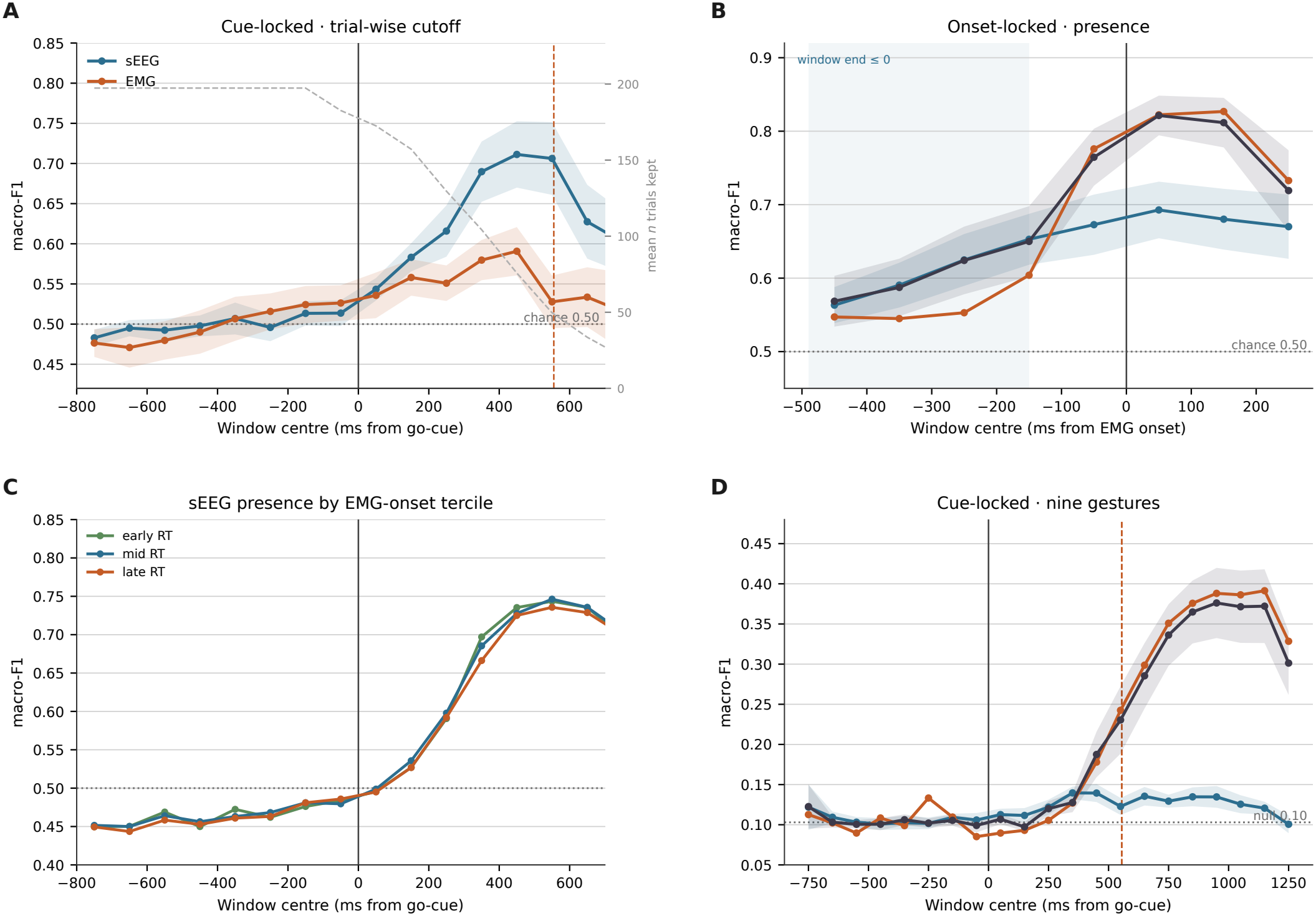
Movement presence before detected EMG onset; nine-gesture identity stays near chance in sEEG. Within-patient LOSO on the 12-patient subset, 300 ms windows, 100 ms step, plotted at window centres, against quiet rest; scores are the best of two to five classifiers (Methods). (A) Cue-locked presence after dropping any trial whose window ends less than 50 ms before that trial’s detected onset. Pre-cue decoding is at chance; sEEG rises after the cue. (B) Locked to detected EMG onset. The shaded band marks windows that end at or before onset. (C) Cue-locked sEEG presence split by within-patient tercile of EMG-onset latency: the rise does not track reaction time. (D) Cue-locked nine-gesture identity: sEEG stays near chance (0.11–0.14); EMG rises after onset. Ribbons: SEM across patients.

Every trial was cued by a moving bionic hand, so the post-cue rise could reflect vision or action observation as well as motor preparation. Two observations were made: the rise did not shift with the patient’s own reaction time (slope of rise time on reaction-time tercile 0.01, CI [*−*0.08, 0.13]; Fig. 4C), and contacts in visual areas decoded post-cue presence as well as motor contacts (0.616 in five patients versus 0.606 in six; only one patient had both).

Nine-gesture identity from sEEG stayed near chance in every window (0.115–0.135; Fig. 4D), whereas EMG identity rose after onset to 0.360. Aligning sEEG to EMG onset was tested: 100 ms bins of HFA and beta power aligned to onset gave 0.125, below whole-window features on the same trials (0.164) and no better than cue alignment (0.140) or *±*300 ms jitter (0.125).

### E. Movement information is graded across contacts

Patient-level coverage did not predict decoding. Across the anatomy set, Spearman *ρ* between the fraction of motor and motor-related contacts and sEEG F1 was 0.20 for presence (*p* = 0.37, CI [*−*0.26, 0.56]) and 0.00 for identity, with or without control for contact count, and decoders restricted to motor contacts, often one to four per patient, detected presence as well as decoders restricted to non-motor contacts (0.667 versus 0.668).

Contact location mattered at the level of single contacts (Fig. 5). Presence AUC averaged 0.718 for motor (*n* = 36), 0.692 for motor-related (*n* = 107) and 0.635 for non-motor contacts (*n* = 101). In the nested mixed model, motor and motor-related contacts exceeded non-motor ones by 0.081 (CI [0.038, 0.135]) and 0.066 (CI [0.041, 0.088]; electrode-level permutation *p* = 0.0004 and 0.0002, Holm-adjusted *p* = 0.0004). Hemisphere had no effect. The same ordering held within patients: in the 11 patients with both motor and non-motor contacts, presence AUC was 0.100 higher on motor contacts (*p* = 0.005), and in the 20 with motor-related and non-motor contacts it was 0.056 higher on motor-related contacts (*p <* 0.001). Among areas, the supplementary motor area and the parietal and central operculum ranked highest after empirical-Bayes shrinkage, whereas premotor contacts (22 contacts in 9 patients) shrank to near zero (Fig. 5E). For identity, AUC was about 0.53 in every class, and neither class term left the permutation null (*p* = 0.16 and 0.10).

**Fig. 5.**
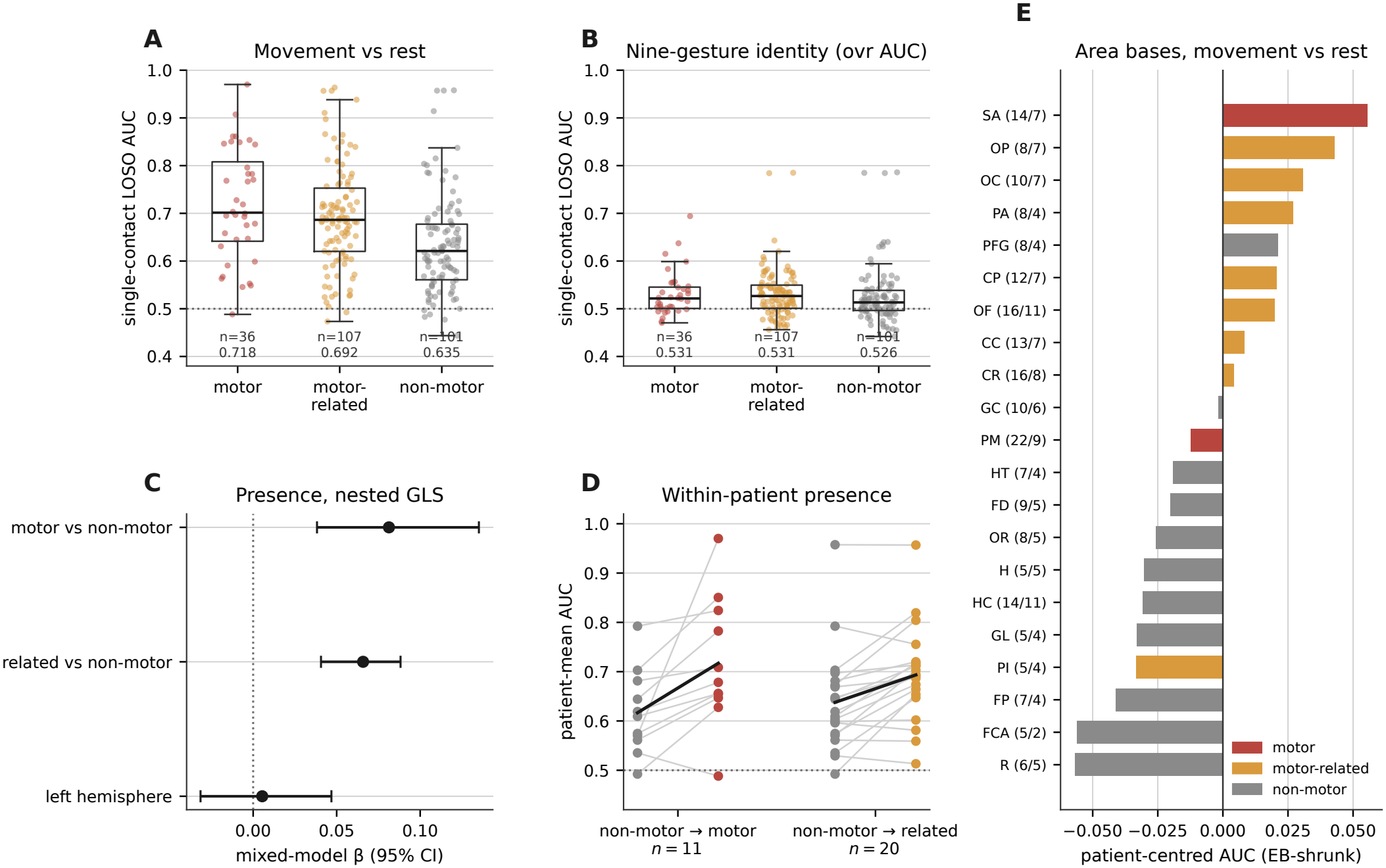
Single-contact decoding (anatomy set; 244 labelled contacts, shrinkage LDA). (A) LOSO ROC-AUC for movement versus rest by anatomical class; points are contacts, boxes show quartiles, numbers give *n* and the mean. (B) One-versus-rest macro AUC for nine gestures: about 0.53 in every class. (C) Nested mixed-model coefficients for presence (patient and electrode random intercepts; 95% CI from a patient bootstrap). (D) Within-patient mean presence AUC: non-motor versus motor (*n* = 11 patients) and non-motor versus motor-related (*n* = 20). (E) Patient-centred, empirical-Bayes-shrunk presence AUC by area (contacts/patients in parentheses); areas with at least five contacts in at least two patients.

### F. Movement information is multi-band and time-varying

Cue-locked time–frequency maps against quiet rest showed a post-cue beta decrease of about *−*0.5 dB in every anatomical class and a low-frequency increase that reached a permutation cluster only on motor contacts: 2–16 Hz from the cue to +0.74 s, mean +1.10 dB (11 patients with motor contacts; cluster *p* = 0.018; Fig. 6A). Motor-related (*n* = 19) and non-motor (*n* = 18) maps had the same layout without a significant cluster (minimum *p* = 0.225 and 0.106). Locked to onset, motor beta desynchronization deepened to *−*1.22 dB, still short of a cluster (minimum *p* = 0.057). Because these maps average contacts within a class, focal HFA can be diluted.

**Fig. 6.**
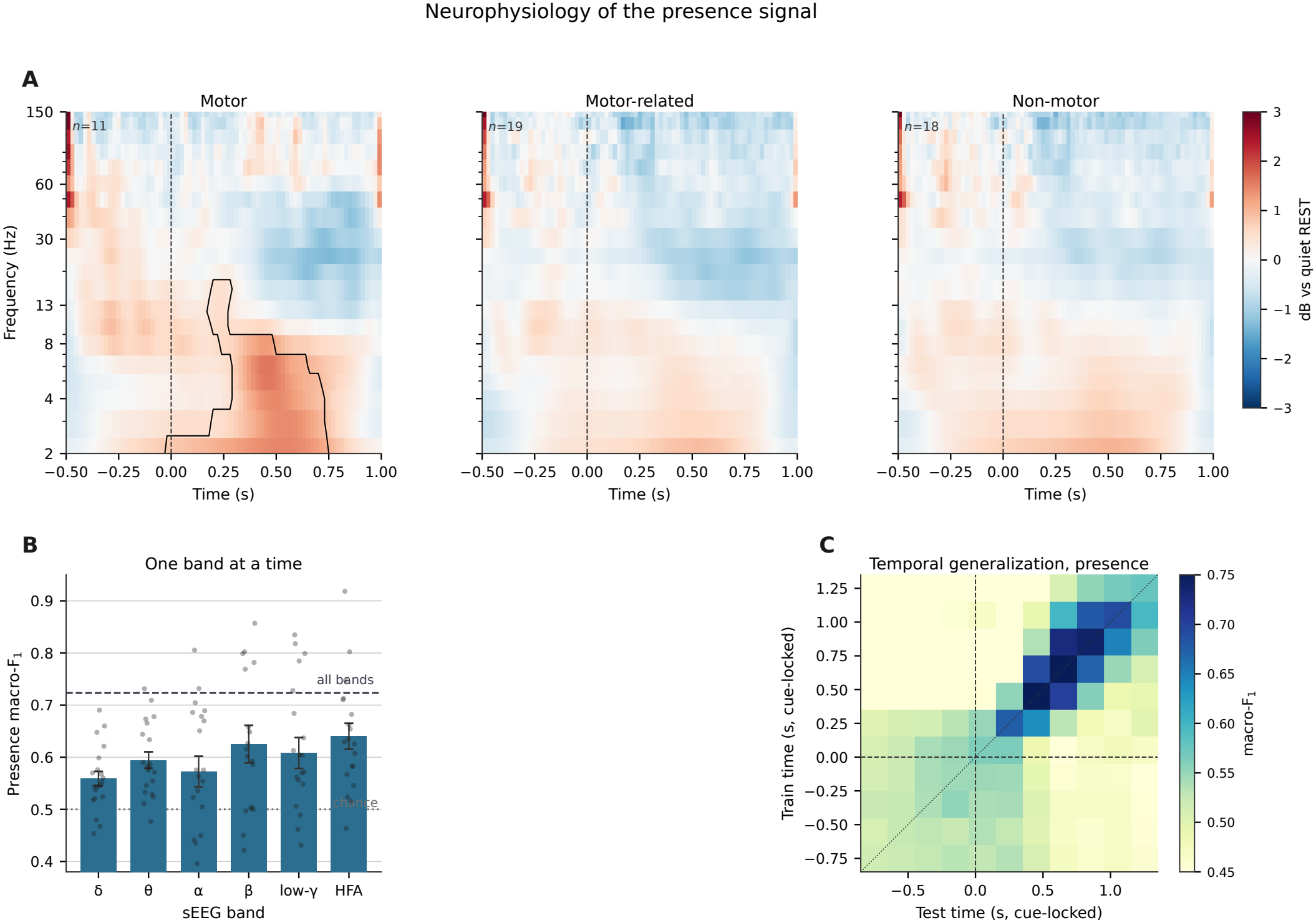
Spectral and temporal structure of the movement signal. (A) Cue-locked Morlet maps of class-mean contacts, dB versus quiet rest. Black outline: cluster *p <* 0.05 (motor only; 2–16 Hz, cue to +0.74 s). (B) Within-patient LOSO (20 patients), one sEEG band at a time, gesture versus quiet rest. Dots: patients; bars: mean *±* SEM; dashed: all bands (0.723); dotted: chance 0.50. (C) Temporal generalization of presence on the 12-patient subset (300 ms windows, axes at window centres). The matrix is diagonal after the cue.

Decoding one band at a time did not support a purely low-frequency account (Fig. 6B) [17]. Every band decoded presence above chance: delta 0.559, theta 0.595, alpha 0.573, beta 0.625, low gamma 0.608 and HFA 0.640 (all *p ≤* 0.012), against 0.723 for all features. Removing HFA lowered the full model to 0.689 (*p* = 0.014), whereas removing any other single band left 0.720–0.729. HFA alone was not reliably better than beta alone (+0.009, *p* = 0.78). Nine-gesture identity stayed near 1*/*9 in every band (highest HFA, 0.134).

Temporal generalization of presence was diagonal rather than square (Fig. 6C) [40]. A decoder trained and tested at the same window gave mean F1 0.634, whereas off-diagonal cells were at chance (0.501; difference +0.133, CI [0.101, 0.162], *p <* 0.001). After the cue, the diagonal rose to 0.714 (peak 0.804 at a window centred 650 ms after the marker), while the post-cue off-diagonal square was only 0.551. Windows that ended before the cue gave 0.527; this analysis did not apply the trial-wise cutoff used above, so early movers may contribute to that small excess. The post-cue code therefore changed from window to window and did not form a stable preparatory state.

### G. A weak class-level organization

A 4-class family task and a 9-class identity task cannot be compared against 1*/K* alone. We therefore built class-matched three-way problems that either crossed families or stayed within one (Fig. 7D). sEEG separated gestures across families better than within flexions (0.412 versus 0.363; difference +0.049, CI [0.020, 0.080], *p* = 0.010), and within-family scores were not above 1*/*3 (flexions 0.363, *p* = 0.072; pinches 0.363, *p* = 0.17). Pairwise accuracy was likewise higher for between-class than for within-class pairs (+0.042, CI [0.022, 0.066], *p* = 0.003). In representational terms, the class model predicted the sEEG pairwise structure after the EMG pairwise structure was included as a covariate (partial *β* = +0.039, CI [0.021, 0.061], *p* = 0.002). All three contrasts survived Holm correction. Against the permutation null, family and both within-family tasks exceeded chance (family 0.316 versus 0.239; flexions 0.265 versus 0.238, *p* = 0.029; pinches 0.374 versus 0.316); against nominal 1*/K*, only family did. Of the single bands, only HFA (0.290, *p* = 0.009) and beta (0.271, *p* = 0.028) decoded family above 1*/*4, and family generalized weakly along the diagonal in time (0.263 versus 0.236 off the diagonal, *p <* 0.001). A cascade that first predicted the class and then the gesture did not raise nine-way identity (0.155 versus 0.156). The class signal did not survive residualization on EMG.

**Fig. 7.**
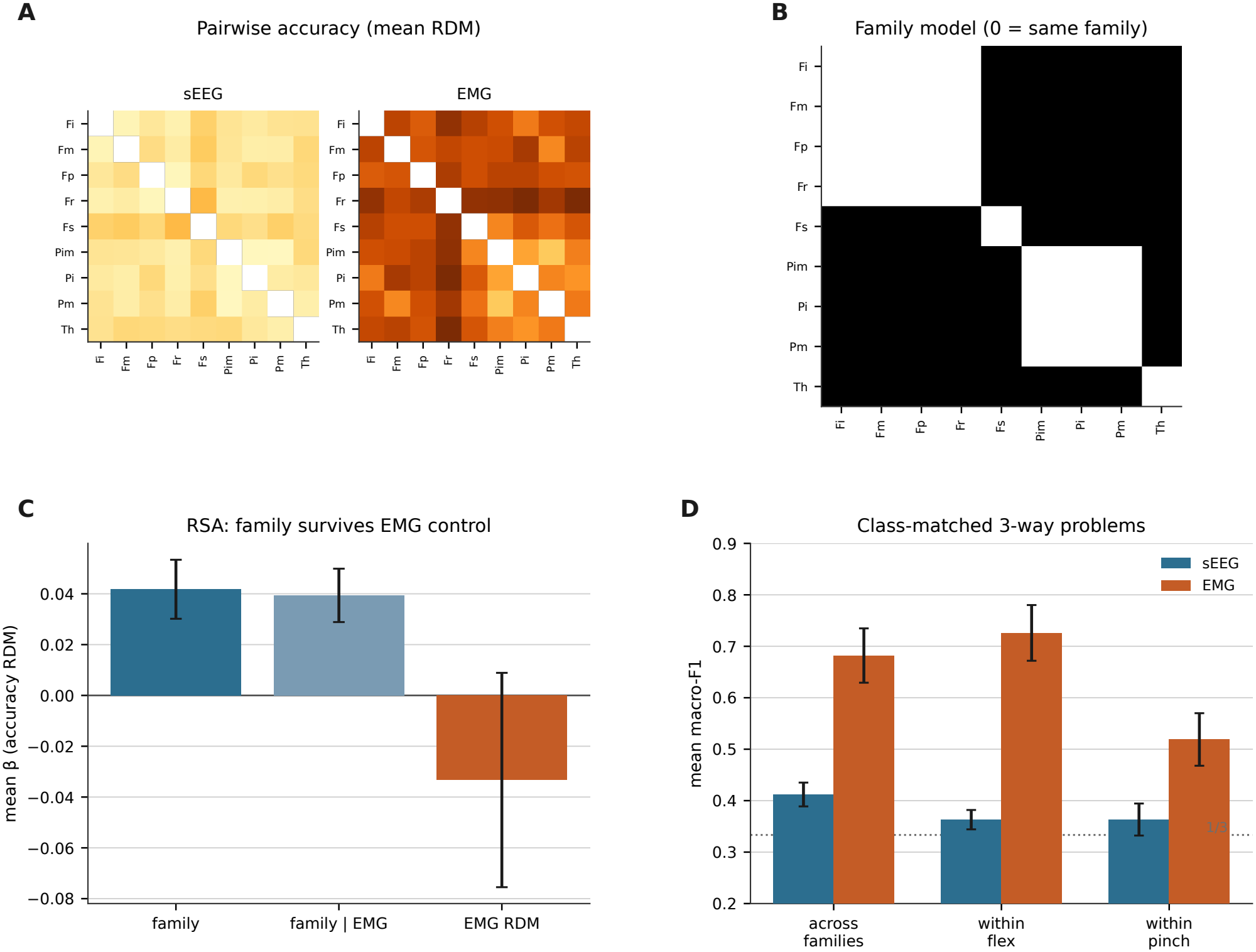
Class-level organization at a matched number of classes (12-patient subset, shrinkage LDA). (A) Mean pairwise LOSO accuracy (9 *×* 9) for sEEG and EMG. (B) Class model: 0 = same family. (C) Representational similarity coefficients on the accuracy dissimilarity matrix; the class term remains after EMG similarity is included. (D) Three-class problems: across classes, within flexions and within pinches. Dotted: 1*/*3.

### H. Movement information was shared across patients; gesture information was not

If a shared sEEG code were buried in single-patient noise, averaging across patients should reveal it. Averaging same-class trials across *k* patients improved presence steadily, from 0.73 at *k* = 1 to 0.90 at *k* = 11 with anatomy-aware summaries (0.72 to 0.85 with summaries over all contacts), whereas the same patients without averaging stayed at about 0.72 and class-shuffled pairing at 0.50 (Fig. 8A). Nine-gesture identity stayed at about 0.15 for every *k*, and family rose only from 0.30 to 0.33 (Fig. 8B). Holding out each patient’s last session and taking *z*-scores from the first session only gave the same picture: presence rose from 0.70 to 0.86, and identity stayed near 0.13. The averaged presence signal transferred to new patients only partly: a decoder trained on the average of *k* patients reached 0.59–0.62 on a patient outside the group, independently of *k*, while identity transfer stayed at chance (Fig. 8C). Normalization had a similar effect in LOPO. In the 14-patient subset, *z*-scoring the held-out patient with its own unlabeled data raised presence from 0.564 to 0.631 (*p <* 0.001), above the target of 0.62 set in advance, whereas borrowing another patient’s statistics did not (0.555). Taking the *z*-score from a first-session calibration segment gave 0.614; in all 22 patients the corresponding values were 0.553 raw and 0.596 with calibration. Identity stayed at chance with or without normalization.

**Fig. 8.**
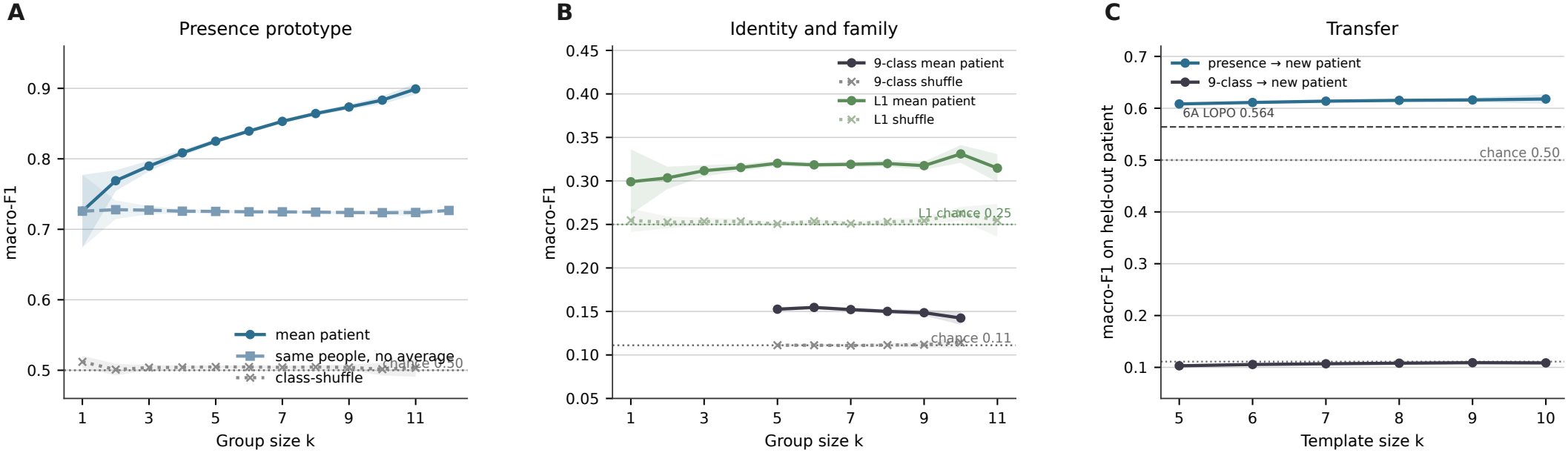
Averaging across patients (sEEG only; 12-patient subset; patient-wise *z*-scoring; anatomy-aware summaries). Cross-validation is stratified five-fold on the averaged trials. (A) Movement versus rest decoded from trials averaged across *k* patients. The average improves with *k*; the same patients without averaging and class-shuffled pairing do not. (B) Nine-gesture identity stays near 0.15 for every *k*; action family rises only slightly. (C) Training on the average of *k* patients and testing on a new patient: presence about 0.60 and independent of *k* (dashed: raw LOPO in the 14-patient subset, 0.564); identity at chance. Ribbons: 95% interval across overlapping groups, descriptive only.

## IV. Discussion

### A. sEEG informative about movement preparation and presence, EMG informative about gestures

Here we investigated whether hand movements could be decoded from low-channel clinical sEEG. We found that sEEG detected the upcoming movement and did it before forearm EMG onset. It weakly separated action classes such as flexing versus pinching. Nine-gesture identity was decoded well from EMG but very weakly from sEEG. Table V lists the seven explanations we tested for the weak sEEG identity scores. Each method reliably showed that a movement signal was present. The signal started before the EMG onset, it varied in strength across electrodes, and it became clearer when averaged.

**TABLE V.** One dissociation, tested from seven directions. Each row is an alternative explanation for why SEEG identifies the gesture so poorly, the analysis that tested it, and its effect on movement presence (and family) and on nine-gesture identity in sEEG.

| If identity decoding is weak because … | Test | Presence (and family) | Nine-gesture identity |
|---|---|---|---|
| sEEG is drowned out when combined with EMG | Separate selectors; stacking; equivalence test; log-loss | sEEG+EMG not above EMG (+0.013, n.s.) | sEEG+EMG ≡ EMG; separate selectors lower F1; stacking does not exceed EMG |
| the sEEG signal is muscle | Coherence; residualization on all EMG features; bipolar derivations | Presence remains above chance (0.590); family falls to chance | Falls to chance; facial and ocular muscles not recorded |
| we look at the wrong moment | Trial-wise cutoff; windows ending at detected onset; causal and gap-window filters | Rises after the cue; present in windows ending at onset (0.680 at 300 ms, 0.608 at 50 ms) | Near chance in every window; onset alignment lowers F1 (0.125) |
| we sample the wrong anatomy | Patient-level coverage; contact groups; single-contact decoding (clinical labels) | Motor > motor-related > non-motor contacts | AUC ≈0.53 in every class |
| the categories are too fine | Class-matched three-way problems; representational similarity | Across families 0.412 vs within flexions 0.363; family structure beyond EMG similarity | Within-family not above 1/3; cascade does not help |
| single patients are too noisy | Averaging same-class trials across *k* patients | Grows with *k* (0.73 to 0.90) | ≈0.15 for all *k* |
| patients differ in scale | Unlabeled within-patient normalization in LOPO | 0.564 to 0.631 | Stays at chance |

### B. A distributed representation of cued movement

The movement signal was detected using a comparison against the inter-trial interval. It started after the cue, and it preceded forearm EMG onset. This early activity was temporally correlated with the cue as it did not shift with the participant’s reaction time. Additionally, electrodes in visual areas decoded it as well as motor contacts, which probably reflects the visual and action-observation processing.

The movement signal was distributed across the recording sites but graded: non-motor contacts decoded it at AUC 0.64, motor-related ones at 0.69 and motor ones at 0.72. That non-motor contacts still carry this signal agrees with the report where grasping was decoded from sEEG recorded in distributed non-motor areas [20]. Widespread, movement-unspecific character of movement-related desynchronization and premovement potentials are well known from the EEG studies [21], [22]. Additionally, the ranking of areas, with the supplementary motor area and the operculum first, fits the role of medial-wall motor areas in initiating self-paced and cued movements [44], [45] and of parieto-opercular regions in grasp [46].

We found a mixed spectral picture of sEEG modulations. Every band carried movement signal. HFA was the strongest single band and the only one whose removal reliably hurt the full model. What neither spectral band provided was a usable gesture code. sEEG was informative of “a movement is coming,” not “this movement is coming” [47].

Across patients, this signal strengthened when patients were averaged and transferred to new patients at about 0.60. The residual identity information within patients did not average, did not transfer and did not respond to calibration.

### C. Movement class was decoded more robustly than the exact gesture

A sparse depth sample that separates flexion from pinch more reliably than index from middle, at a matched number of classes, is consistent with the previous studies showing finger representations overlap [23], [24] and synergies for natural hand postures [26], [28]. Additionally, stimulation of precentral cortex evokes whole actions rather than isolated muscle twitches [25], [27]. An electrode placed a few centimetres from the motor cortex hand area is likely to sample such actions rather than the digit. EMG, by contrast, records the mechanical solution itself, which is why EMG solves the within-class problem (0.65 for the four flexions). Nine-gesture sEEG exceeded both 1*/*9 and the permutation null, so we do not claim that finger information was absent from the recorded signals. We claim that, with clinically placed contacts and the present amount of data, it was much weaker than movement-class information and far weaker than the gesture information in forearm EMG. Individual fingers can be decoded when the hand area is densely sampled [4], [5].

### D. Implications for bedside interfaces

Where forearm EMG was available, it outperformed sEEG at every level, including movement presence (0.786 versus 0.722), and adding sEEG improved neither presence nor identity. A role for clinical sEEG is therefore limited to two situations: when peripheral signals are absent or unreliable, as after paralysis, and in the interval between the cue and detectable muscle activity, where sEEG decoded movement at 0.680 and forearm EMG at 0.595 in 300 ms windows ending at detected onset. In both, sEEG can signal that a cued movement is coming and, at most, its family, and calibrate to a new patient without labels.

### E. Limitations

Implants were sparse and not randomized; groups of motor sites often held one to four contacts and are unpaired across patients. No contact was confirmed in primary motor or somatosensory hand cortex, and contact coordinates were not reconstructed, so anatomical classes rest on clinical labels. Every trial was cued by a moving bionic hand, so motor preparation cannot be separated from vision or action observation. Not every analysis could be run on the full within-patient set: time-resolved decoding, fusion, class-matched problems, cross-patient averaging and empirical chance used a 12-patient subset, and several of these analyses report the best of several classifiers rather than the fixed LDA (Table II). Residualization on EMG was run on MOVE versus the open-hand REST epoch rather than on quiet rest. Forearm EMG residualization does not control facial, cervical or ocular muscles, and the clinical export filters of the raw recordings were not re-derived; causal and gap-window controls address but do not remove that risk. Time–frequency maps average contacts within a class, so focal HFA can be diluted, and temporal generalization did not apply the trial-wise cutoff. With about a dozen trials per gesture per session, identity decoders are data-limited; we did not estimate learning curves, and we used classical feature-based decoders rather than covariance-based or deep models, which might extract more.

## V. Conclusion

In sEEG recorded at the bedside, sparse contacts carried information that a cued hand movement was about to start after the cue. Gesture identity was decoded from forearm EMG and poorly from sEEG. This dissociation held across fusion strategies, muscle-leakage controls, time windows, anatomical classes, taxonomies, cross-patient averaging and normalization. Motor locations carried more of the movement signal, but no cortical location yielded usable nine-gesture identity. BCIs built on such clinical implants can detect a cued movement and can be coupled with EMG to identify the gesture.

## Author Contributions

E.K. and N.T. contributed equally. O.K., A.Z., G.S. and M.L. conceptualized the study questions and designed the experiments. A.Z. conducted the neurosurgery. N.T. and G.S. conducted the recordings. E.K. and N.T. analyzed the data. E.K., N.T., O.K., A.Z., G.S. and M.L. wrote the manuscript).

## Data and Code Availability

Data and code are available upon request.

## Acknowledgment

The authors thank the patients and the clinical team of the Pirogov National Medical and Surgical Center. Timur Sajfutdinov helped with incorporation of the bionic hand in the experimental setup. Anna Makarova and Nadezhda Starodubtseva contributed to experimental software and research coordination.

